# CRISPR screens reveal selective BCL11A regulation by SAGA core to silence fetal hemoglobin

**DOI:** 10.64898/2026.12.16.774558

**Authors:** Shicong Zhu, Marlena Langdon, Anisha Jackson, Quynn Hotan, A. Josephine Thrasher, Megan Saari, Yue Shao, Qingzhou Chen, Osheiza Abdulmalik, Andy J. Minn, Junwei Shi, Elizabeth A. Traxler

## Abstract

Reactivation of the fetal globin genes (*HBG1/2*) compensates for abnormal adult β-globin in β-hemoglobinopathies. *BCL11A*, *ZBTB7A*, and *NFIA/X* are known *HBG* repressors, but much remains to be learned about their transcriptional regulation. Through a multi-tiered approach combining genome-wide scale and focused candidate CRISPR screens, we identified the transcriptional co-activator complex SAGA (Spt-Ada-Gcn5 acetyltransferase) as a novel *HBG* repressor. SAGA is a highly conserved, multi-subunit protein assembly that promotes gene transcription via histone acetylation and deubiquitination. CRISPR targeting of five different subunits were enriched in *HBG*-highly expressing cells without impairing cellular fitness, with SAGA core subunits *TAF5L* and *TAF6L* producing the strongest effects. Depletion of either subunit increased *HBG* expression in both HUDEP2 cells and primary human erythroblasts, validating the novel developmental role of SAGA core subunits as *HBG* repressors. Transcriptional profiling revealed that *TAF5L* or *TAF6L* depletion markedly reduced the expression of *BCL11A* and *ZBTB7A* but had little effect on most other known *HBG* regulators. Genomic profiling and phenotypic rescue studies revealed that SAGA occupies the *BCL11A* and *ZBTB7A* loci to promote their transcription, with BCL11A functioning as a critical effector of *HBG* repression. Thus, despite its canonical role as a general transcriptional coactivator, select SAGA subunits exert gene-specific functions on *BCL11A*, revealing a previously unrecognized pathway controlling fetal hemoglobin expression.

**Key Points:**

1. Multi-tiered CRISPR screens demonstrate the transcriptional co-activator SAGA complex regulates fetal hemoglobin expression.
2. SAGA core subunits TAF5L and TAF6L support the transcription of master fetal hemoglobin regulators BCL11A and ZBTB7A.

## Introduction

Increased fetal hemoglobin (HbF) ameliorates the clinical severity of sickle cell disease and β-thalassemia, making HbF induction a major therapeutic goal. During fetal development, erythroid cells express the fetal β-like globin genes (*HBG1/2*) to form fetal hemoglobin. Shortly after birth, erythroid cells undergo a developmental switch to predominantly express the adult β-like globin genes (*HBB* and *HBD*).^1^ Transcriptional repressors BCL11A,^2,3^ ZBTB7A,^4^ and NFIA/X^5,6^ bind directly to the *HBG* promoters and silence their expression. Reducing expression of BCL11A remains a central therapeutic strategy for β-hemoglobinopathies.^7,8^ Targeting its erythroid specific intronic enhancer (+58kb) by gene editing is now FDA-approved, but its high cost and potential toxicities limit its wide usage. Therefore, there is an urgent need to advance our understanding of *HBG* regulatory pathways and to identify additional novel therapeutic targets.

Erythroid specific gene expression programs are established through complex interactions of genomic regulatory elements, transcription factors, and a wide spectrum of coregulators. While sequence-specific transcription factors are often viewed as the key control point for gene specificity, less is known about the potential gene selectivity of widely expressed transcriptional coregulators and their contribution to developmentally regulated functions. We previously developed a multi-tiered genome editing screening strategy to uncover novel regulators of fetal hemoglobin expression.^9^ Here, we identified members of the SAGA (Spt-Ada-Gcn5-Acetyltransferase) transcriptional co-activator complex as novel HBG repressors. SAGA is a highly conserved, multi-subunit complex comprising over 20 proteins that are organized into five modules – the core, histone acetyltransferase (HAT), deubiquitinase (DUB), Transformation/Transcription Domain Associated Protein (TRRAP), and splicing modules.^10^ In mammalian cells, SAGA regulates gene transcription via acetylation of histone H3 lysine 9 (H3K9ac) at active promoters and removal of ubiquitin from the histone H2B (H2Bub) in gene bodies.^11,12^

Based on prior work, perturbation of SAGA components might be expected to be detrimental for erythroid differentiation. Knockdown of the enzymatic subunit of SAGA’s HAT module, *KAT2A,* in primary human hematopoietic cells inhibited erythroid lineage commitment.^13^ Moreover, mice with erythroid-selective knockout of *Taf10*, a core subunit of both TFIID and SAGA, died at E13.5 from anemia.^14^ However, since these subunits may assemble into additional coregulator complexes, it remains an open question whether their erythroid functions were linked to SAGA. A recent study examined the roles of additional SAGA components during murine hematopoiesis and indicated that various SAGA subunits function differentially throughout blood cell development.^15^ However, whether and how this seemingly general transcription coregulator contributes to gene selectivity remains unclear.

Here we identify the SAGA core module subunits *TAF5L* and *TAF6L* as required for fetal hemoglobin silencing during erythropoiesis. Loss of either raises *HBG* transcription without compromising erythroid differentiation or fitness. We show that SAGA sustains the expression of the *HBG* repressors *BCL11A* and *ZBTB7A* and establish *BCL11A* as a critical downstream mediator of SAGA-dependent fetal globin silencing. Our findings highlight how a general transcriptional coactivator complex can exert gene and developmental stage-specific transcriptional control, revealing a new layer of regulation within the fetal-to-adult hemoglobin switch.

## Methods

### HUDEP2 cell culture

Human umbilical cord blood–derived erythroid progenitor 2 (HUDEP2) cells were cultured in expansion phase and differentiation phase as previously described^9^.

### Primary human CD34^+^-derived erythroblast culture

CD34^+^ hematopoietic stem and progenitor cells (HSPCs) were obtained from mobilized peripheral blood of healthy adult donors from the Fred Hutchinson Cancer Research Center. Cells were thawed, expanded in expansion medium for 4 days and then differentiated in a 3-phase erythroid differentiation protocol as previously described.^9^

### RNP Cas9 editing via electroporation

Ribonucleoprotein (RNP) complexes were assembled by incubating 50 pmol of SpCas9 protein (IDT) with 300 pmol of chemically modified sgRNA (Synthego) in a sterile PCR tube at room temperature for 15 minutes. On day 0 of phase I erythroid differentiation, 1 × 10^5^ CD34^+^ HSPCs were washed with PBS before resuspension in P3 solution (Lonza). The assembled RNP complexes were added to the cell suspension and electroporated using a 4D-Nucleofector system (Lonza) with program DZ-100.

### Rescue Experiments

BCL11A-ER (estrogen receptor) rescue experiments were conducted as previously described^9^. Briefly, HUDEP2 cells were transduced by BCL11A-HA-ER-IRES-CFP lentivirus after SAGA gene disruption. CFP+ cells were isolated by FACS. Cells were differentiated for 3 days in the presence of 0.1 μM tamoxifen to induce BCL11A-ER.

### HPLC

CD34^+^-derived erythroblasts were washed with 1× PBS and lysed in MiliQ water for 30 minutes on ice. Cellular debris was pelleted by centrifugation at 1,6000×*g* at 4°C. Hemoglobin composition was analyzed by ion-exchange high-performance liquid chromatography (HPLC) with a Hitachi D-7000 Series (Hitachi Instruments, Inc., San Jose, CA), and a weak cation-exchange column (Poly CAT A: 35 mm × 4.6 mm, Poly LC, Inc., Columbia, MD). Cleared lysates were compared to commercial standards containing approximately equal amounts of HbF, A, S, and C (Helena Laboratories, Beaumont, TX) as reference isotypes. Hemoglobin isotype peaks were eluted with a linear gradient of phase B from 0 to 80% at A410 nm (Mobile Phase A: 20 7 mM Bis-Tris, 2 mM KCN, pH 6.95; Phase B: 20 mM Bis-Tris, 2 mM KCN, 0.2 M sodium chloride, pH 6.55).

### RNA-seq library construction

For poly(A) mRNA-seq, 500 ng total RNA was used for library preparation. After poly(A) selection (Vazyme, N403), mRNA fragmentation, and cDNA synthesis, the strand specific library was prepared using stranded mRNA-seq Lib Prep Kit for Illumina (Vazyme, NR606).

### Chromatin Immunoprecipitation (ChIP)

ChIP was performed as previously described with minor changes^16,17^. For fixation, Pol II and TAF5L–HA chromatin immunoprecipitation followed by sequencing (ChIP-seq) was performed using single- and double-cross-linking protocols, respectively. For Pol II ChIP-seq, HUDEP2 cells were cross-linked with 1% formaldehyde in PBS for 10 min. For TAF5L–HA ChIP-seq, cells were double cross-linked using 1% formaldehyde and 2 mM disuccinimidyl glutarate (DSG). Cross-linking was quenched with 1 M glycine, and the cells were pelleted and washed with PBS.

For chromatin immunoprecipitation, cells were lysed for 30 min on ice in cell lysis buffer containing 10 mM Tris-HCl (pH 8.0), 10 mM NaCl and 0.2% IGEPAL supplemented with protease inhibitors and phenylmethylsulfonyl fluoride (PMSF). For Pol II ChIP-seq, nuclei were lysed for 30 min on ice in 1 mL nuclear lysis buffer per 20 million cells. The buffer contained 50 mM Tris-HCl (pH 8.0), 10 mM EDTA and 1% SDS supplemented with protease inhibitors and PMSF. Chromatin was sonicated using a Bioruptor Pico (Diagenode) for 8 min with 30-s on/off cycles in Easy mode. For TAF5L–HA ChIP-seq, nuclei were lysed in 300 μL nuclear lysis buffer per 10 million cells and sonicated for 14 min with 30-s on/off cycles in Advanced mode at medium frequency. Insoluble material was removed by centrifugation, and nuclear extracts were diluted with ice-cold PBS to a final SDS concentration of 0.1%. The cleared chromatin was incubated overnight at 4 °C with protein A/G beads pre-bound to an Rpb1 NTD antibody for Pol II ChIP-seq (D8L4Y, Cell Signaling Technology, #14958) or an HA-tag antibody for TAF5L–HA ChIP-seq (C29F4, Cell Signaling Technology, #3724). The beads were sequentially washed with low-salt wash buffer (20 mM Tris-HCl, pH 8.0, 2 mM EDTA, 50 mM NaCl, 1% Triton X-100 and 0.1% SDS), high-salt wash buffer (20 mM Tris-HCl, pH 8.0, 2 mM EDTA, 500 mM NaCl, 1% Triton X-100 and 0.01% SDS), LiCl wash buffer (10 mM Tris-HCl, pH 8.0, 1 mM EDTA, 250 mM LiCl, 1% IGEPAL and 1% sodium deoxycholate), and TE buffer (10 mM Tris-HCl, pH 8.0, and 1 mM EDTA). All washes were performed on ice using ice-cold buffers.

For library construction, chromatin was eluted from the beads in 200 μL elution buffer containing 100 mM NaHCO₃ and 1% SDS. Input and immunoprecipitated samples were treated with 4 μL RNase A (10 mg/mL) and 12 μL 5 M NaCl for 30 min at 37 °C. Samples were subsequently treated with 6 μL proteinase K (20 mg/mL), and cross-links were reversed overnight at 65 °C. After addition of 10 μL 3 M sodium acetate, DNA was purified using the QIAquick PCR Purification Kit (Qiagen, #28104). ChIP-seq libraries were prepared using the NEBNext Ultra II DNA Library Prep Kit and sequenced as paired-end 150-bp reads on an Illumina NovaSeq X Plus platform (Novogene).

### Fixation CUT&Tag library construction

Briefly, 10,000 HUDEP2 cells were freshly collected and treated with pre-chilled nuclear extraction (NE) buffer to isolate nuclei. The extracted nuclei are cross-linked by 0.1% formaldehyde and quenched with 2.5 M glycine. Cross-linked nuclei were captured using Concanavalin A (ConA) beads at room temperature. The remaining steps followed the manufacturer’s instructions for the kit (Vazyme, TD904).

## Results

### Genome-wide CRISPR screen nominates selective subunits of SAGA as *HBG* **repressors**

To comprehensively identify fetal hemoglobin regulatory pathways, we mined our prior two-tiered CRISPR screen in HUDEP2 cells. The initial genome-wide CRISPR-Cas12a screen identified 211 candidate genes and was followed by a secondary, focused Cas9 screen^9^. Cas9-expressing HUDEP2 cells were transduced with the focused library, differentiated, and separated by high or low *HBG* expression (Figure 1A). sgRNA abundance was quantified by next generation sequencing to examine sgRNA effects on *HBG* expression and cellular fitness during erythroid differentiation. Interestingly, sgRNAs targeting multiple subunits of the Spt-Ada-Gcn5 acetyltransferase (SAGA) complex were highly enriched in HBG-high cells (Figure 1B). CRISPR targeting of SAGA genes *TAF5L*, *TAF6L*, *TADA1* and *SUPT7L* were among the strongest candidates in the screen. Notably, cellular fitness was preserved, indicating that these particular SAGA components are dispensable for essential cellular functions in erythroid cells (Figure 1C).

**Figure 1.**
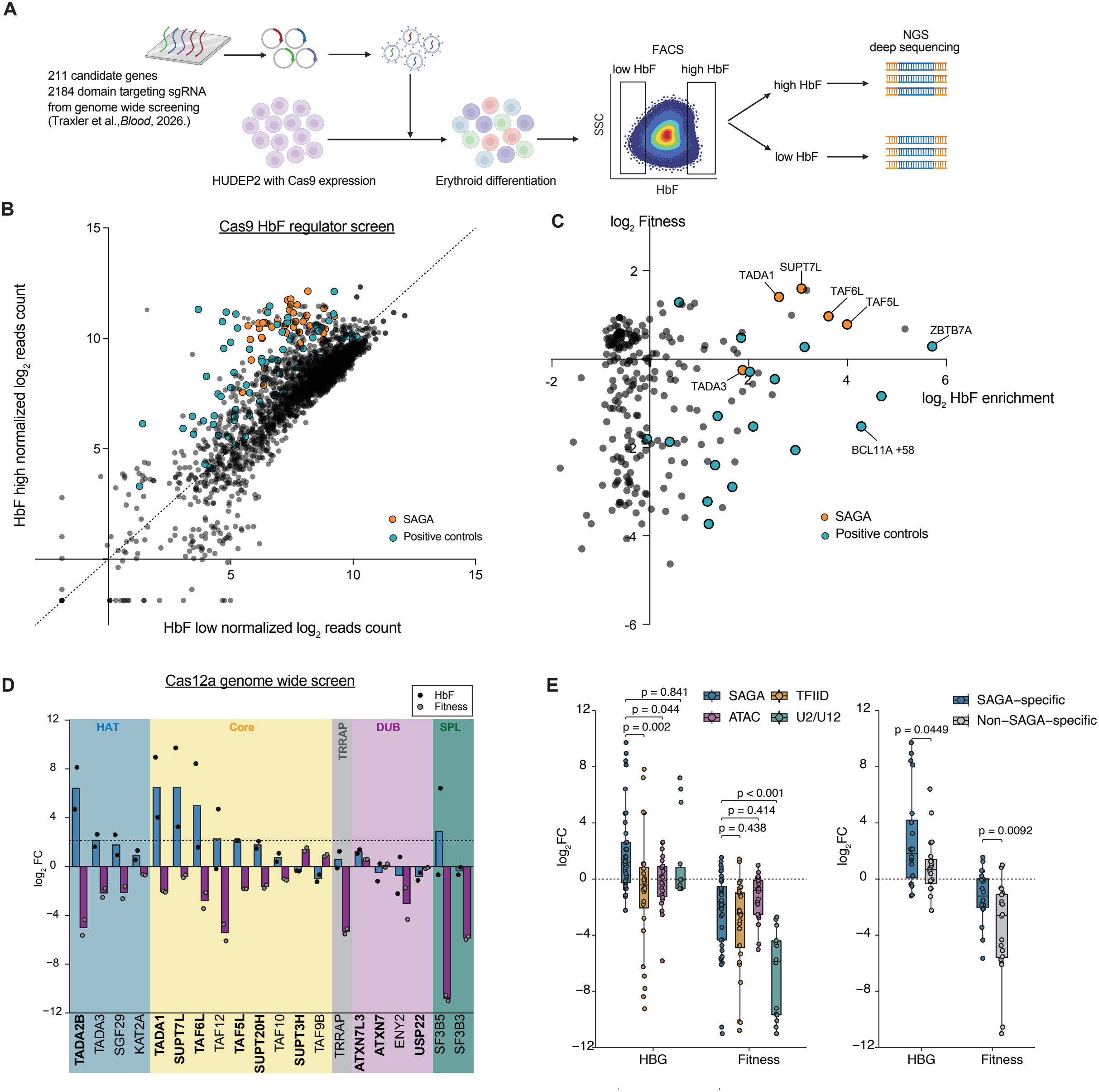
Genome-wide and focused candidate CRISPR screens identify SAGA complex subunits as repressors of fetal hemoglobin. **A**. Schematic of the prior pooled CRISPR screening strategy. A focused CRISPR-Cas9 screening library comprising 2,184 domain-targeting sgRNAs against 211 candidate genes was generated based on the results of a genome-wide CRISPR-Cas12a screen^9^. The library was introduced into Cas9-expressing HUDEP2 cells. Following erythroid differentiation, cells were separated into HBG-high and HBG-low fractions by fluorescence-activated cell sorting (FACS), and sgRNA abundance in each fraction was quantified by next-generation sequencing. B. Scatter plot of sgRNA read count abundance in both HBG-high vs. HBG-low fractions from focused candidate Cas9 screen. sgRNAs targeting SAGA subunits are shown in orange and positive control *HBG* regulators are shown in cyan; all other sgRNAs are shown in grey. C. Dot plot of the relationship between *HBG* enrichment and cellular fitness of candidate genes. Each dot represents median sgRNA for each gene, with selected SAGA subunits (orange dots) and established *HBG* regulators (cyan dots). D. sgRNA enrichment for *HBG* enrichment (blue bars and black dots) and fitness (purple bars and grey dots) from the whole genome-wide Cas12a screen of all SAGA subunits. Bars depict the mean value of fold change (FC) and dots show the effect of individual replicates. SAGA modules are denoted by background shade: cyan (HAT), yellow (core), grey (TRRAP), purple (DUB), and light blue (splicing). SAGA specific subunits are shown as bold. E. Comparison of *HBG* enrichment and fitness scores among sgRNAs targeting SAGA, ATAC, TFIID and U2/U12 spliceosome components (left), and between SAGA-specific and shared SAGA subunits (right). *p* values were calculated using a two-sided unpaired student’s *t*-test.

Human SAGA is a transcriptional co-activator complex comprised of >20 proteins that are organized into 5 functional modules: the core, TRRAP, histone acetyltransferase (HAT), deubiquitination (DUB), and splicing modules (Figure S1).^10,18^ SAGA regulates gene expression through several mechanisms, including transcription initiation through recruitment of TATA-box binding protein via the TRRAP module, direct chromatin modifications through the HAT and DUB modules, and co-transcriptional processing by the splicing module (SPL).^19^ To define which SAGA components are critical for *HBG* silencing, we compared the effects of different modules within SAGA complex on *HBG* enrichment and cellular fitness in our genome-wide screen. CRISPR-targeting of distinct subunits in the core and HAT modules increased *HBG* enrichment (Figure 1D). By contrast, targeting components of SAGA’s splicing module, which are shared with U2/U12 spliceosome, severely reduced fitness during erythroid cell survival. The U2-machinery is broadly involved in pre-mRNA splicing, likely explaining the severe fitness defect.^20^ CRISPR targeting DUB module subunits did not evidently affect *HBG,* suggesting it is dispensable for *HBG* silencing. These results indicate that SAGA’s role in *HBG* expression is associated with the core and HAT modules (Figure 1D and S1).

Because numerous subunits of SAGA are shared with other multi-subunit complexes including TFIID,^18,21^ ATAC,^22^ and U2/U12 spliceosome,^20,23,24^ we next asked whether *HBG* regulation was specific to SAGA. The strongest effects on *HBG* were observed with SAGA-specific subunits, whereas targeting components of the other complexes did not produce comparable *HBG* enrichment (Figure S1). Even further, SAGA-specific subunits produced greater increases in *HBG* enrichment with less impact on cellular fitness than shared subunits (Figure 1E). Therefore, disrupting SAGA-specific subunits increases *HBG* expression without detrimental effects on cell survival. Together, these findings suggest that the various SAGA modules have distinct functions, where core and HAT subunits may preferentially contribute to *HBG* repression.

### *TAF5L* or *TAF6L* depletion increases HBG in primary human erythroblasts and HUDEP2 cells

Our combined CRISPR screens revealed that SAGA core subunits *TAF5L* and *TAF6L* had the strongest effect on *HBG* expression while preserving cellular fitness (Figure 1C). We therefore evaluated the effects of *TAF5L* or *TAF6L* depletion in primary human erythroblasts and HUDEP2 cells. Peripheral blood CD34^+^ hematopoietic stem and progenitor cells from healthy donors were electroporated with Cas9 ribonucleoprotein complexes containing a negative-control sgRNA, a positive-control sgRNA targeting the *BCL11A* +58 erythroid enhancer, or two independent sgRNAs each targeting *TAF5L* or *TAF6L*. Cells were differentiated into erythroblasts for 15 days using a three-phase erythroid culture system (Figure 2A). Both *TAF5L* sgRNAs and *TAF6L* sgRNAs reduced respective protein levels by day 7 (Figure 2B). At late-stage differentiation, disruption of either *TAF5L* or *TAF6L* increased HBG protein expression without an evident reduction in HBB levels (Figure 2C). *TAF5L*- or *TAF6L*-edited cells showed increased percentages of HbF-positive cells by intracellular flow cytometry, increased HbF fractions by high-performance liquid chromatography (HPLC), and increased *HBG* mRNA abundance by reverse-transcription quantitative real-time PCR (qRT-PCR) (Figure 2D-F and Figure S2A-B). sgRNAs targeting *TAF5L* or *TAF6L* elevated HbF levels by HPLC from 10.37 ± 4.97% in control cells to 31.10 ± 8.65% and 26.28 ± 0.98%, respectively. Notably, the magnitude of HbF induction following SAGA disruption was comparable to that achieved by targeting the *BCL11A* +58 erythroid enhancer (28.88 ± 11.53%), a clinically validated target for *HBG* activation (Figure 2E and Figure S2B). Moreover, *HBG* induction was not accompanied by erythroid differentiation defects, as *TAF5L* or *TAF6L* depletion did not alter *HBA* or *HBB* mRNA levels compared with the non-targeting control (Figure S2A). Further, erythroid maturation kinetics progressed normally, as determined by flow cytometry for erythroid cell surface markers CD71 and CD235a (Figure S2C). Collectively, these findings highlight the therapeutic potential of targeting SAGA core subunits, with disruption of *TAF5L* or *TAF6L* increasing *HBG* production without evidently impairing erythroid differentiation.

**Figure 2.**
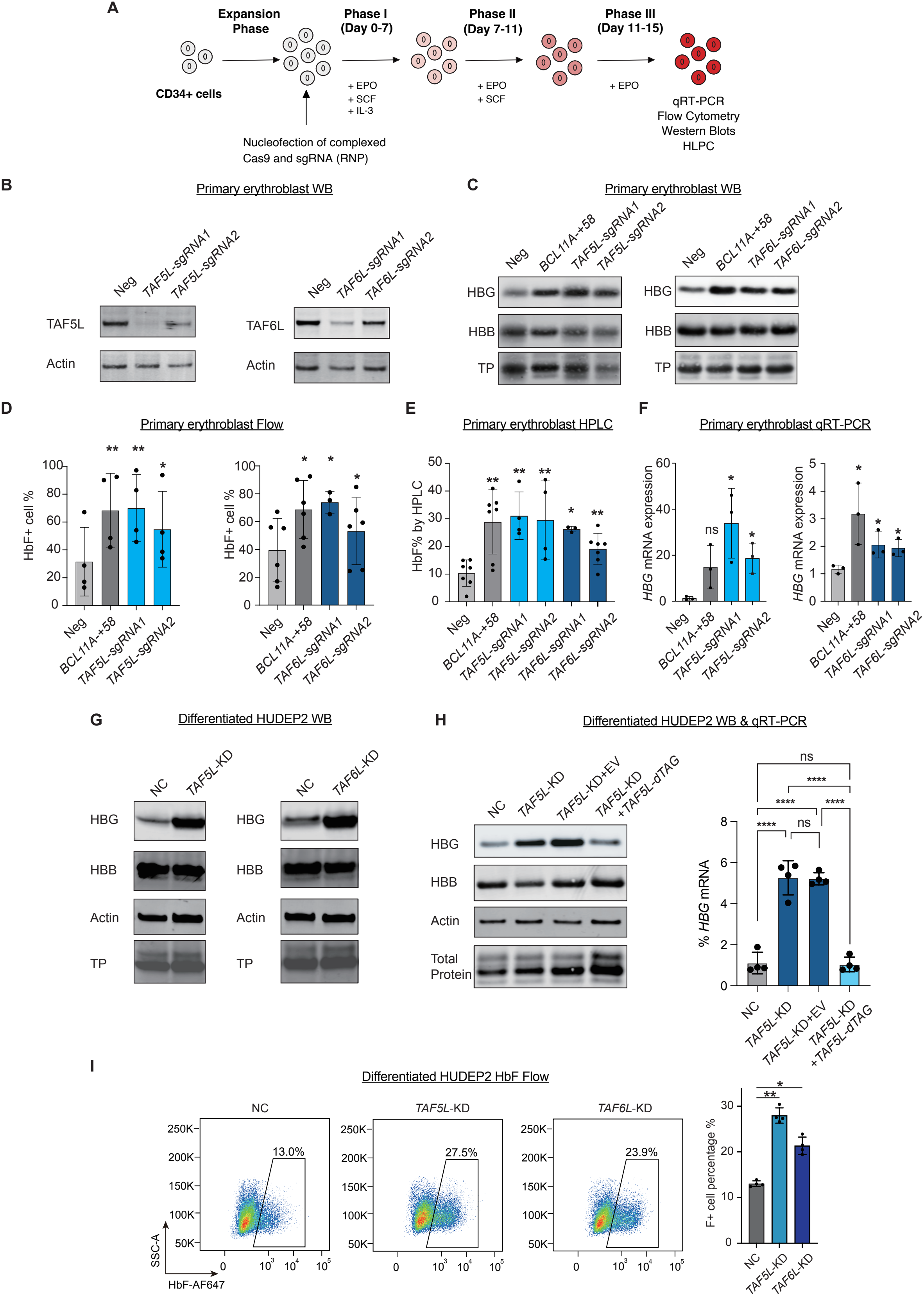
Depletion of *TAF5L* or *TAF6L* increases fetal hemoglobin in primary human erythroblasts and HUDEP2 cells. **A.** Experimental scheme for editing and erythroid differentiation of human CD34^+^ cell derived hematopoietic stem and progenitor cells (HSPCs). CD34^+^ cells were electroporated with Cas9-sgRNA ribonucleoprotein complexes during expansion. After 3 phases of erythroid differentiation, HBG expression was measured by quantitative real-time PCR (qRT-PCR), flow cytometry, immunoblotting, and HPLC. B. Western blot (WB) analysis of TAF5L and TAF6L expression during erythroid differentiation compared to negative control (Neg). C. Western blot analysis of HBG and HBB protein expression in late-stage erythroid cultures (day 15) after *TAF5L* or *TAF6L* disruption. D. Quantification of HbF^+^ cell percentage after depletion of *TAF5L* (left) or *TAF6L* (right), measured by flow cytometry. Each dot represents a biological replicate. E. Percentage of HbF fraction after *TAF5L* or *TAF6L* disruption, measured by HPLC. Each dot represents a biological replicate. F. *HBG* mRNA abundance by qRT-PCR after disruption of *TAF5L* or *TAF6L*. Each dot represents a biological replicate. G. Western blot analysis of HBG and HBB expression level in differentiated HUDEP2 cells with *TAF5L* or *TAF6L* CRISPRi knockdown compared to non-targeting, negative control (NC). H. Western blot analysis of HBB and HBG after *TAF5L* depletion and *TAF5L* rescue in differentiated HUDEP2 cells (left panel). *HBG* mRNA as percentage of β-like transcripts by qRT-PCR (right panel). Each dot represents a biological replicate. I. Representative flow-cytometry plots and quantification of HbF+ HUDEP2 cells after *TAF5L* or *TAF6L* depletion. Each dot represents a biological replicate. Data are represented as the mean ± SD. For panel D, E, F, I, *p*-values were calculated by two-sided unpaired Student’s *t*-test. For panel H, *p*-values represent one-way ANOVA ****, *p* < 0.0001, ns, not significant.

Next, we disrupted *TAF5L* and *TAF6L* expression in HUDEP2 cells using CRISPR interference (CRISPRi) (Figure S3A). We designed CRISPRi sgRNAs targeting either *TAF5L* or *TAF6L* transcriptional start site (TSS) to recruit dead-Cas9-KRAB to repress transcription. CRISPRi targeting significantly reduced mRNA and protein expression of either *TAF5L* or *TAF6L* and raised *HBG* expression as well as HbF+ cell percentage compared with negative control sgRNA (Figure 2G-I and Figure S3B-C). Given the close proximity of *TAF5L* with its neighboring gene, *URB2*, we performed a genetic rescue experiment to establish whether *HBG* induction is specific to *TAF5L* deficiency (Figure 2H and Figure S3A). Overexpression of TAF5L fused to HA and FKBP12^F36V^ degradation tag (dTAG)^25^ in *TAF5L*-deficient CRISPRi cells completely restored *HBG* mRNA and protein expression to normal levels (Figure 2H and Figure S3D). Taken together, these studies in primary erythroid and HUDEP2 cells validate TAF5L and TAF6L as novel regulators of HBG production.

### SAGA depletion reduces *BCL11A* and *ZBTB7A* expression

To identify SAGA dependent regulators of *HBG* transcription, we carried out RNA sequencing in differentiated HUDEP2 cells. Relative to non-targeting controls, *TAF5L* depletion resulted in 1,962 upregulated and 1,802 downregulated genes, whereas *TAF6L* depletion resulted in 1,531 significantly upregulated and 1,246 downregulated genes (*p*_adj_ < 0.05, fold change > 1.5) (Figure 3A and S4A). As expected, *HBG1/2* were strongly induced genes in both conditions, and *TAF5L* and *TAF6L* were strongly downregulated. Differential gene expression did not appear to be driven by differentiation defects, with only mild changes in individual erythroid genes (Figure 3B and S4B).

**Figure 3.**
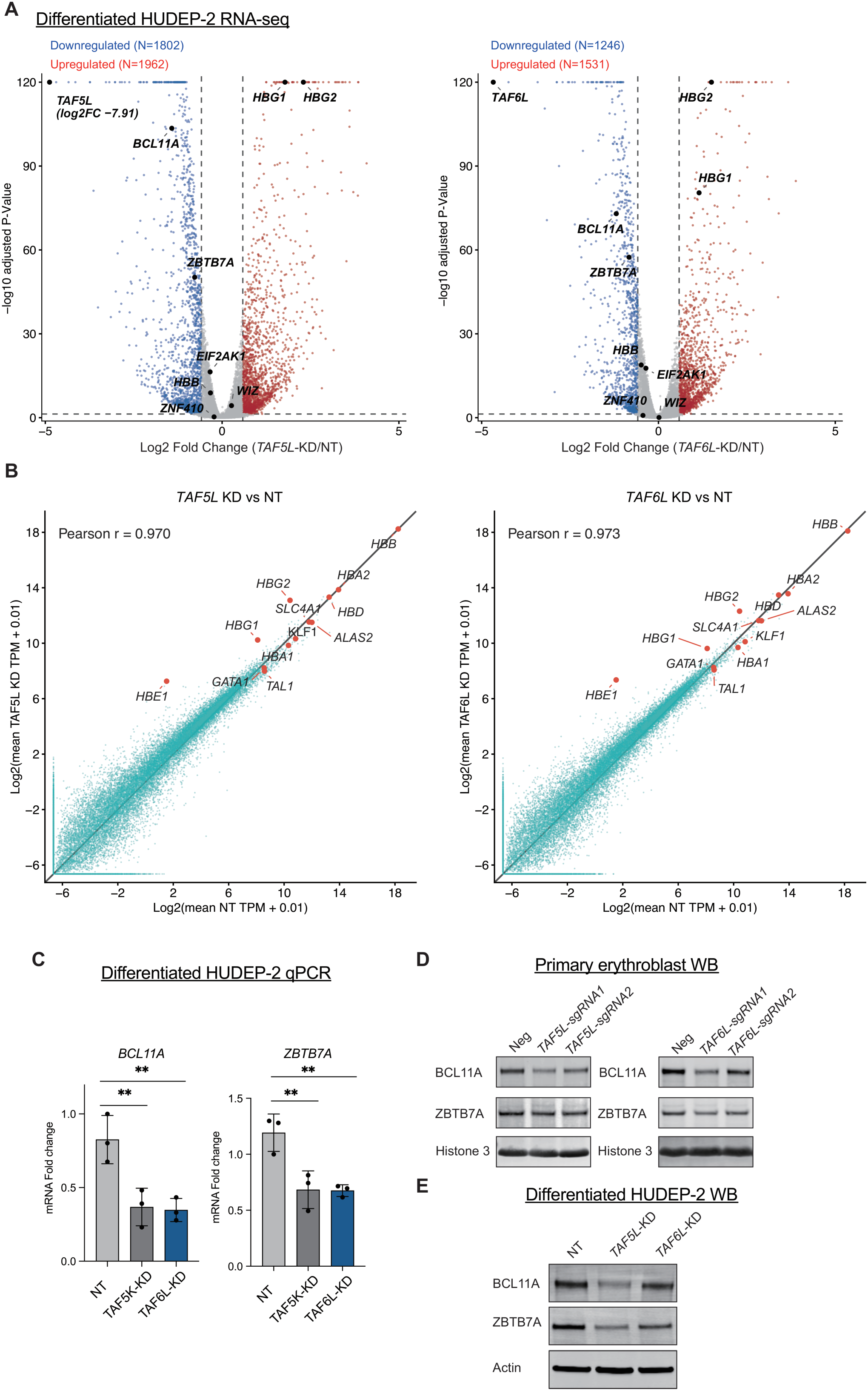
TAF5L or TAF6L depletion reduces BCL11A and ZBTB7A mRNA expression. **A.** RNA-sequencing data after *TAF5L* or *TAF6L* depletion, represented as volcano plots for differentially expressed genes (DEGs). DEGs determined by DEseq-2 (Fold change>1.5, *p*_adj_ <0.01) and are labeled by red and blue dots respectively. Selected globin genes and known *HBG* regulators are labelled. B. Scatter plot of normalized gene expression from RNA-sequencing, correlating NT and SAGA depletion in differentiated HUDEP2 cells. Red dots highlight the erythroid differentiation and maturation related genes. The gene expression is quantified as transcripts per million (TPM). C. qRT-PCR for *BCL11A* and *ZBTB7A* mRNA levels in differentiated HUDEP2 cells after *TAF5L* or *TAF6L* depletion. Each dot represents a biological replicate. *p*-values were calculated using a two-sided unpaired Student’s *t*-test. **, *p* < 0.01. D-E. BCL11A and ZBTB7A protein expression after *TAF5L* or *TAF6L* disruption in primary human erythroblasts (D) or differentiated HUDEP2 cells (E).

We next evaluated the effects of SAGA disruption on the expression of genes known to regulate hemoglobin switching. While mRNA expression of *ZNF410*, *WIZ1*, *EIF2AK1,* and most other known *HBG* regulators did not change, expression of several repressors was reduced. Most notably, *BCL11A* and *ZBTB7A* were downregulated with *TAF5L* or *TAF6L* deficiency (Figure 3A and S4A). Indeed, *BCL11A* mRNA and protein levels were consistently reduced after *TAF5L* or *TAF6L* depletion both in HUDEP2 cells and primary human erythroblasts. While *ZBTB7A* expression was reduced in SAGA depleted HUDEP2 cells, but its protein level is more modestly decreased in primary cells (Figure 3C-E). Altogether, SAGA supports expression of key fetal globin repressors *BCL11A* and *ZBTB7A*.

### SAGA sustains RNA polymerase II occupancy at target genes

Because SAGA functions in transcription initiation, we asked whether transcriptional changes following SAGA depletion are associated with altered RNA polymerase II (Pol II) occupancy. Pol II ChIP-seq in expanding HUDEP2 cells revealed reduced occupancy with *TAF5L* or *TAF6L* deficiency compared to cells expressing negative control sgRNA via CRISPRi knockdown. *TAF5L* depletion reduced Pol II occupancy at 3,431 regions and increased at 879 regions, whereas *TAF6L* depletion reduced occupancy at 803 regions and increased occupancy at 445 regions (*p*_adj_ < 0.05, fold change > 1.5) (Figure 4A). Notably, Pol II recruitment was reduced at both the *BCL11A* and *ZBTB7A* loci after *TAF5L* or *TAF6L* depletion (Figure 4B), consistent with their reduced transcript abundance (Figure 3A).

**Figure 4.**
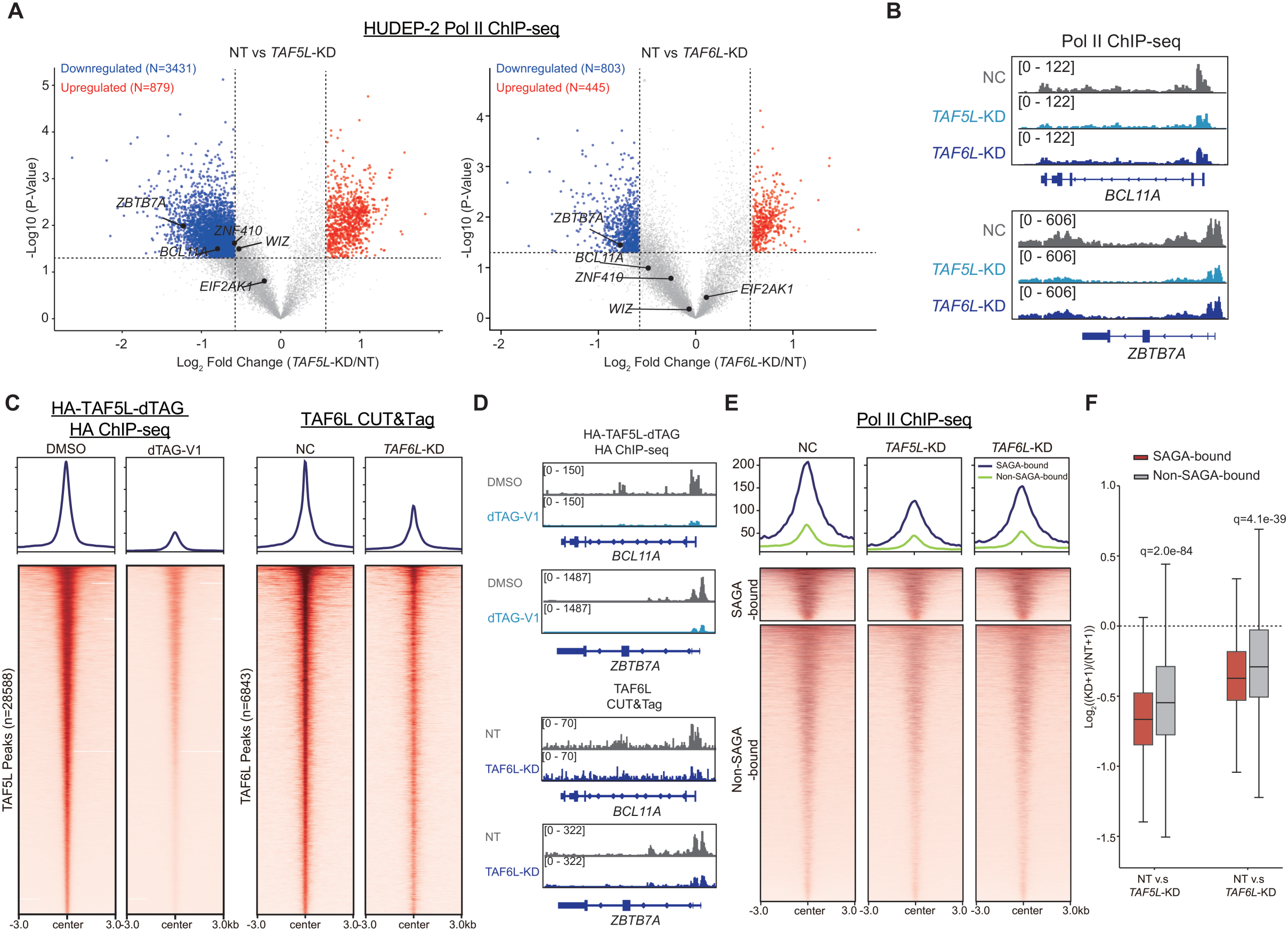
SAGA occupancy supports RNA polymerase II recruitment at SAGA target genes. **A.** Volcano plots showing changes in RNA polymerase II (Pol II) occupancy by ChIP-sequencing after *TAF5L* or *TAF6L* depletion in HUDEP2 cells. Pol II occupancy in intensity was determined by the read counts from TSS to TES. Pol II differentially bound genes (fold change>1.5, *p*_adj_-value <0.05) are labeled by red (increased) and blue (reduced) dots respectively. Selected *HBG* regulators are labelled. B. Pol II occupancy changes at the *BCL11A* and *ZBTB7A* loci after *TAF5L* or *TAF6L* depletion. C. Heatmaps of HA-TAF5L ChIP-seq signal changes and TAF6L fixation CUT&Tag signal changes after *TAF5L* or *TAF6L* depletion. Signals were centered on peak summits and displayed across ±3 kb. D. Genomic localization of SAGA subunit (TAF5L or TAF6L) occupancy at *BCL11A* and *ZBTB7A* after *TAF5L* or *TAF6L* depletion. E. Heatmaps of Pol II ChIP-seq signal at SAGA-bound (n = 3,285) and non-SAGA-bound (n = 17,315) in non-targeting (NT) control and SAGA-depleted cells (*TAF5L*-KD and *TAF6L*-KD). Regions were centered on peak center and displayed across ±3 kb. F. Boxplot of Pol II occupancy at SAGA-bound and non-SAGA-bound loci after *TAF5L* or *TAF6L* depletion. Statistical significance was assessed using a two-sided Wilcoxon rank-sum test, followed by BH correction. Exact adjusted *q*-values are shown.

To distinguish primary from secondary effects of SAGA function, we profiled TAF5L and TAF6L chromatin occupancy. We performed multiple technical approaches, and epitope-tagged ChIP-seq with double-crosslinking and CUT&Tag with fixation yielded the most robust and specific signal for TAF5L and TAF6L, respectively. HA-TAF5L ChIP-seq identified 28,588 peaks, and TAF6L CUT&Tag identified 6,843 peaks (Figure 4C and Figure S5A, B). Acute degradation of TAF5L with small molecule ligand dTAG^V^-1 treatment for six hours effectively depleted HA-TAF5L chromatin signal.^25^ Similarly, *TAF6L* knockdown dramatically reduced TAF6L occupancy, supporting the specificity of the respective profiles (Figure 4C, D). To clarify the roles of SAGA on Pol II recruitment, we defined SAGA-binding loci as the 4,545 regions shared between TAF5L and TAF6L. SAGA target sites were strongly enriched at promoter regions (Figure S5C), and SAGA occupancy was reduced at *BCL11A* and *ZBTB7A* promoters after *TAF5L* or *TAF6L* depletion (Figure 4D).

To determine whether SAGA-bound genes were preferentially sensitive to loss of SAGA, we intersected the 4,545 shared SAGA sites with 20,600 TSS-associated Pol II peaks. This identified 3,285 SAGA-bound (15.94%) and 17,315 non-SAGA-bound (84.05%) Pol II loci (Figure S5D), indicating that SAGA occupies only a subset of actively transcribed promoters. Although *TAF5L* or *TAF6L* depletion reduced Pol II occupancy in both groups, the decrease was significantly greater at SAGA-bound loci (Figure 4E, F). Together, these results indicate that SAGA selectivity supports transcription at a subset of genes, including the *HBG* repressors *BCL11A* and *LRF*, by promoting Pol II recruitment at their promoters.

### SAGA regulates *HBG* through BCL11A

Results obtained upon prolonged loss-of-function can be confounded by secondary effects. We therefore generated a degradation system^25^ in which TAF5L can be rapidly depleted following dTAG^V^-1 treatment to identify the most direct effects of SAGA. dTAG^V^-1 markedly reduced HA-TAF5L within four hours by protein expression, compared to DMSO control treatment (Figure 5A). When dTAG^V^-1 treatment was initiated 24 hours after induction of erythroid differentiation, TAF5L depletion was followed by increased fetal globin expression by 3 days after degradation (Figure 5B).

**Figure 5.**
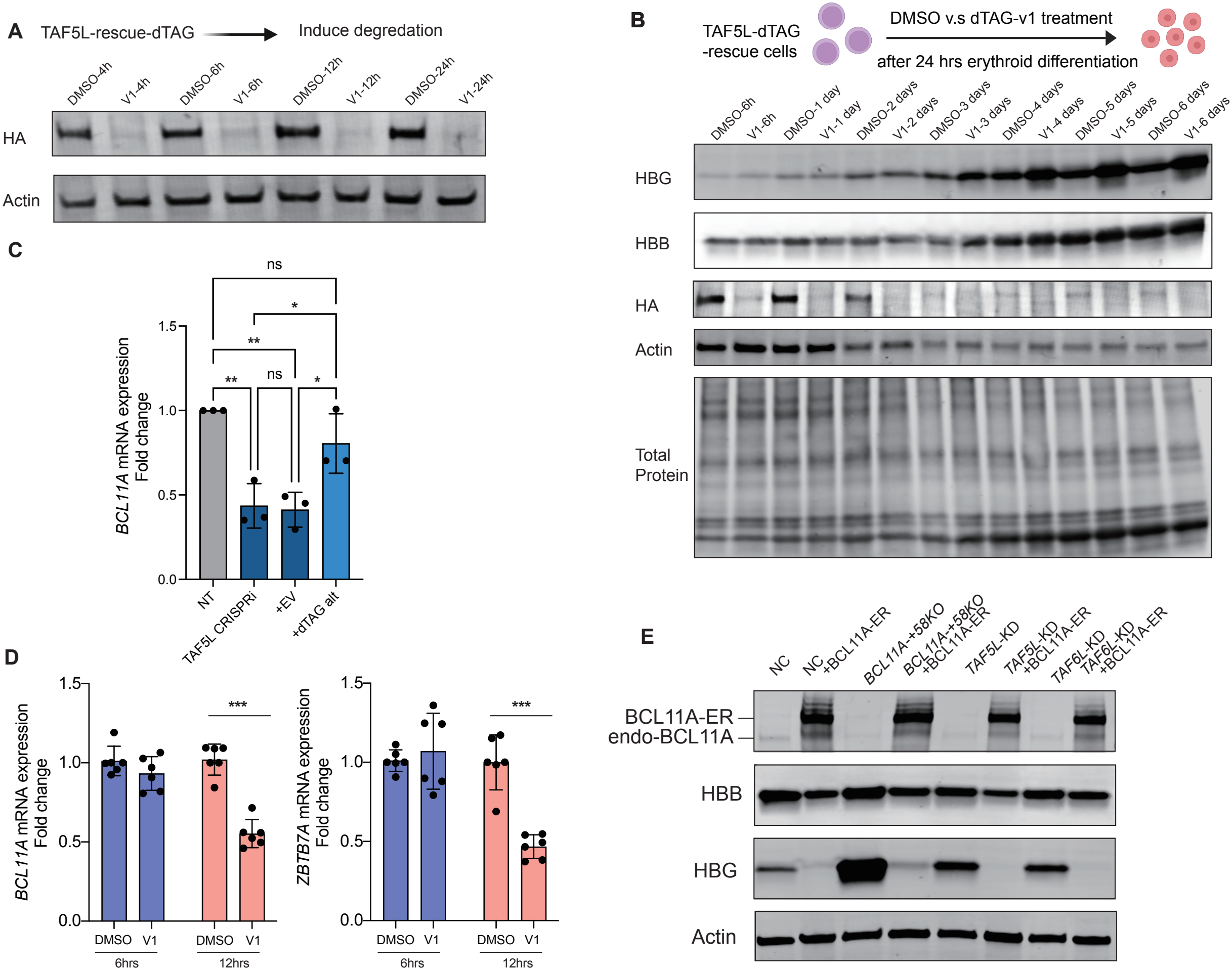
*TAF5L* depletion regulates *HBG* via BCL11A. **A**. Time-course of TAF5L-dTAG protein degradation by western blot of treated with either vehicle (DMSO) or dTAG^V^-1 ligand for 4, 6, 12 or 24 hours. B. Experimental scheme of rapid degradation system during erythroid differentiation. Protein expression of HBG, HBB and HA-TAF5L were analyzed from 6 hours to 6 days after 1 μM dTAG^V^-1 treatment during differentiation. C. *BCL11A* mRNA levels by qRT-PCR with non-targeting (NT) control, *TAF5L* knockdown (*TAF5L*-KD), empty vector (EV), and *TAF5L*-dTAG overexpression. D. *BCL11A* and *ZBTB7A* mRNA levels by qRT-PCR after 6 hours and 12 hours upon TAF5L acute degradation. Data are represented as the mean ± SD, n=6 (2 biological replicates 3 technical replidates). *p*-values shown as two-sided unpaired Student’s *t*-test. ***, *p* < 0.001. E. Endogenous *BCL11A*, *BCL11A* with estrogen receptor fusion (BCL11A-ER), HBG, and HBB protein levels by Western blot in *TAF5L* or *TAF6L* depleted cells, with or without BCL11A-ER. Cells were treated with 0.1 μM Tamoxifen.

We further validated the link between loss of TAF5L and expression of *BCL11A*. Compared with *TAF5L* deficient cells, *TAF5L* knockdown cells with *TAF5L* overexpression rescued both *HBG* expression (Figure 2H) and *BCL11A* mRNA (Figure 5C). To assess immediate transcriptional effects, we measured *BCL11A* and *ZBTB7A* mRNA levels at 6 and 12 hours after *TAF5L* depletion. Both transcripts were significantly reduced by 12 hours, supporting a direct role for *TAF5L* in maintaining expression of these target genes (Figure 5D).

Finally, we tested whether BCL11A is the functional downstream factor regulating *HBG* expression after SAGA disruption. We introduced a tamoxifen-inducible BCL11A-ER (estrogen receptor) construct into *TAF5L*- or *TAF6L*-deficient HUDEP2 cells. Restoration of BCL11A with tamoxifen treatment sufficiently reduced HBG protein expression to normal levels in both *TAF5L* and *TAF6L* depleted cells, demonstrating that BCL11A is a major downstream factor of the SAGA complex in fetal globin silencing (Figure 5E).

## Discussion

Our studies identify the SAGA transcriptional coactivator complex as a direct regulator of the fetal hemoglobin silencers *BCL11A* and *ZBTB7A*, providing a mechanistic explanation of SAGA’s action on the HBG genes. Phenotypic rescue experiments established *BCL11A* as a major functional SAGA target gene during erythropoiesis. By positioning SAGA upstream of the canonical repressor BCL11A, these findings expand our understanding of how the fetal-to-adult globin switch is maintained and reveal new points of vulnerability that could be exploited therapeutically.

The feasibility of targeting SAGA for therapeutic HBG induction, however, requires careful consideration of context-dependent effects. Our studies suggest that partial loss of *TAF5L* or *TAF6L* may provide a window in which *HBG* is increased without major impairment of erythroid differentiation or maturation. However, loss of *Taf5l*, *Tada2b*, *Tada1* and other SAGA core components in mouse hematopoietic stem and progenitor cells impairs hematopoiesis. One limitation of our study is its focus on the erythroid lineage. The consequences of SAGA disruption likely vary by species, cell type, developmental stage, and mode of inhibition^15^. These observations further emphasize that therapeutic strategies towards this pathway would likely require selective modulation of SAGA activity rather than broad disruption of the complex.

The architecture of SAGA may provide opportunities for such selectivity. Several SAGA components are shared with proteins in other essential transcriptional complexes, including TFIID, ATAC, and the spliceosome.^10,21–24^ In our screens, however, SAGA-specific core subunits (TAF5L, TAF6L, TADA1 and SUPT7L) produced stronger effects on *HBG* and more favorable fitness profiles than components shared with these other complexes. Therefore, SAGA’s role in globin gene regulation is due to SAGA-specific functions rather than overlapping transcriptional machinery. A recent study showed that loss of *TAF5L*, *TAF6L*, or *TADA1* destabilizes the SAGA core and degradation of HAT subunit KAT2A,^27^ providing a possible explanation why both core and HAT module components emerged from our screen. Existing inhibitors and degraders targeting SAGA-associated enzymatic activities provide potential strategies to target SAGA pharmacologically, although compounds directed against KAT2A/KAT2B or other shared subunits may also perturb ATAC and therefore lack SAGA specificity.^28,29^ Our genetic data instead suggest that SAGA-specific interfaces or functional domains may represent more selective therapeutic entry points. Notably, the DUB module did not emerge as an *HBG* regulator in our screens, suggesting that not all SAGA-associated enzymatic activities are relevant for *BCL11A* and *ZBTB7A* transcription. Other studies suggest that SAGA’s enzymatic modifications of chromatin function independently, suggesting they could be inhibited separately.^30–32^

The selectivity of SAGA subunits in *HBG* regulatory function raises important mechanistic questions why and how a broadly expressed coactivator produces gene-specific effects during erythropoiesis. Our genomic profiling data suggest that SAGA occupancy is selective rather than universal. Approximately 15.9% of Pol II-associated loci showed co-occupancy by TAF5L and TAF6L, and these loci preferentially lost Pol II after depletion. This is consistent with acute-depletion studies in yeast, where rapid SAGA loss affected roughly 13% of protein-coding genes. Broader transcriptional effects emerging only after prolonged deletion, likely reflecting secondary consequences.^33^ One possible explanation for SAGA selectivity lies in promoter sequence elements. For instance, SAGA and TFIID are differentially recruited to canonical TATA-box and TATA-like elements to regulate transcription.^34^ It is also possible that preferential interactions between SAGA and context-specific transcription factors contribute to its gene-selective regulatory functions during erythropoiesis. Similar principles have emerged for other multi-subunit chromatin modifying complexes, including BAF and Mediator, in which altered complex assemblies confer cell type and gene-specific functions.^35–39^ Future studies are needed to investigate whether SAGA operates similarly, where distinct SAGA assemblies drive specific control at a subset of genes.

Taken together, this work establishes SAGA as a node in the transcriptional network governing hemoglobin switching, with implications both for understanding the logic of developmental gene regulation and for expanding the therapeutic landscape for β-hemoglobinopathies.

## Acknowledgments

Flow cytometry and cell sorting were performed with the assistance from the Children’s Hospital of Philadelphia Flow Cytometry Core. We are grateful to Drs. Gerd Blobel and Eugene Khandros and members of their laboratories for valuable discussions. HUDEP2 cells were a gift from R. Kurita and Y. Nakamura (RIKEN BioResource Center).

These studies were supported by National Institutes of Health, National Heart, Lung, and Blood Institute (R33HL156158 to O.A.); Office of the Director (DP5OD039467 to E.A.T.); Penn Measey Scholars Program in Molecular Medicine (E.A.T.); Edmunds Family Fellowship (E.A.T); ASH Scholar Award (E.A.T.); Mark Foundation for Cancer Research (J.S.); St. Jude Children’s Research Hospital Collaborative Research Consortium for Sickle Cell Disease (J.S.). The Cooperative Centers of Excellence in Hematology at Fred Hutchinson Cancer Research Center were supported by National Institutes of Health, National Institute of Diabetes and Digestive and Kidney Diseases (DK106829).

## Contributions

S.Z., M.L., and E.A.T. designed experiments, analyzed data, and wrote the manuscript. S.Z., M.L., A.J., Q.H., A.J.T., M.S., and O.A. performed experiments. Y.S., Q.C., and A.J.M. provided technical support for CRISPR screening. J.S. provided conceptual and technical expertise and led the design of CRISPR screening libraries. All authors discussed the results, reviewed and approved the final manuscript.

## Data Availability

Sequencing data will be deposited in NCBI GEO database. All sequencing data is under accession number GSE350038. Reviewer token: enarggcgtfeblyd.

## Supplementary Figure Legends

## Supplementary Figure Legends

**Figure S1. HBG regulators are mainly enriched in SAGA core and HAT modules subunits.**

**A**. Schematic showing the composition of the human SAGA complex and its subunit composition, with the core (yellow box), histone acetyltransferase (HAT) (orange box), deubiquitylation (DUB) (purple box), TRRAP (grey box) and splicing modules (green box). This schematic is adapted from structural biology studies^10,39,40^.

B. Venn diagram shows the composition overlap between SAGA (grey box) with TFIID (yellow box), ATAC (red box) and the U2/U12 spliceosome (green box).

C. Box plots representing HBG enrichment and fitness scores for subunits in indicated SAGA modules. *p*-values were calculated using a two-sided unpaired Student’s *t*-test.

**Figure S2. *TAF5L* or *TAF6L* disruption increases *HBG* and does not significantly alter erythroid maturation in primary human erythroblasts.**

**A**. qRT-PCR analysis of *HBA*, *HBB* and *HBE* mRNA on day 15 differentiation after *TAF5L* or *TAF6L* disruption via Cas9-sgRNA electroporation. Relative gene expression is normalized by *AHSP*.

B. Representative HPLC chromatograms showing HbF (red) and HbA (grey) fractions in the indicated conditions.

C. Bar plot displaying erythroid differentiation kinetics, defined by CD71 and CD235a expression. *p*-value are determined by two-sided unpaired Student’s *t*-test. ns, not significant.

**Figure S3. sgRNA design strategy for *TAF5L* or *TAF6L* CRISPRi repression.**

**A.** Schematic showing the genomic structure of the *TAF5L* and neighboring *URB2* loci (upper panel), *TAF6L* gene locus (lower panel). *TAF5L* and *TAF6L* sgRNA target sequences are highlighted.

B. *TAF5L*, *URB2* and *TAF6L* mRNA relative expression levels in *TAF5L* or *TAF6L* deficient HUDEP2 cells. Data are represented as the mean ± SD, n=6 (2 biological replicates 3 technical replidates). *p*-values shown as two-sided unpaired Student’s *t*-test. ***, *p* < 0.001.

C. TAF5L or TAF6L Western blot after *TAF5L* or *TAF6L* knockdown (KD).

D. Generation of TAF5L-dTAG HUDEP2 cells. Wild-type cells were first subjected to CRISPRi-mediated *TAF5L* depletion, followed by introduction of a GFP-marked TAF5L-dTAG rescue construct and flow sorting (top panel). Immunoblotting distinguishes the TAF5L-dTAG fusion from endogenous TAF5L; actin served as a loading control (bottom panel).

**Figure S4. *TAF5L* or *TAF6L* depletion shows slight impact on erythroid genes with HUDEP2 knockdown.**

**A.** Heatmap shows the relative expression level of known *HBG* regulators. Genes are ranked by fold change from most decreased (top) to increased (bottom) of heatmap, showing row-normalized Z-scores for each gene. Asterisks denote known HBG activators, all remaining are repressor genes. Panel on right denotes log_2_-fold change, with boxes designating statistical significance.

B. Volcano plots showing differentially expressed genes (DEG) after *TAF5L* or *TAF6L* depletion by RNA-sequencing. Significant DEGs were determined by DEseq-2 (Fold change>1.5, adjust *p*-value <0.01) and are labeled by red (increased) and blue dots (decreased) respectively. Erythroid differentiation related genes are labelled.

**Figure S5. Genomic distribution and overlap of TAF5L, TAF6L and RNA polymerase II binding sites.**

**A, B**. Genomic annotation of 6,843 TAF6L CUT&Tag peaks (A) and 28,588 TAF5L ChIP-seq peaks (B). The percentage of peaks in each genomic category is shown at the right. C. Overlap between TAF6L and TAF5L peaks. The 4,545 shared regions were defined as SAGA-binding sites; 1,098 peaks were unique to TAF6L and 24,042 were unique to TAF5L. D. Overlap between 4,545 SAGA-binding sites and 20,600 Pol II TSS-associated peaks. The intersection peaks were defined as SAGA-bound Pol II loci (n = 3,285), whereas Pol II peaks without SAGA overlap were defined as non-SAGA-bound loci (n = 17,315); 1,260 SAGA peaks did not overlap Pol II TSS peaks.

