## Supplementary figures and images for "CRISPR screens reveal selective BCL11A regulation by SAGA core to silence fetal hemoglobin"

### Supplemental Figures

#### Fig.S1

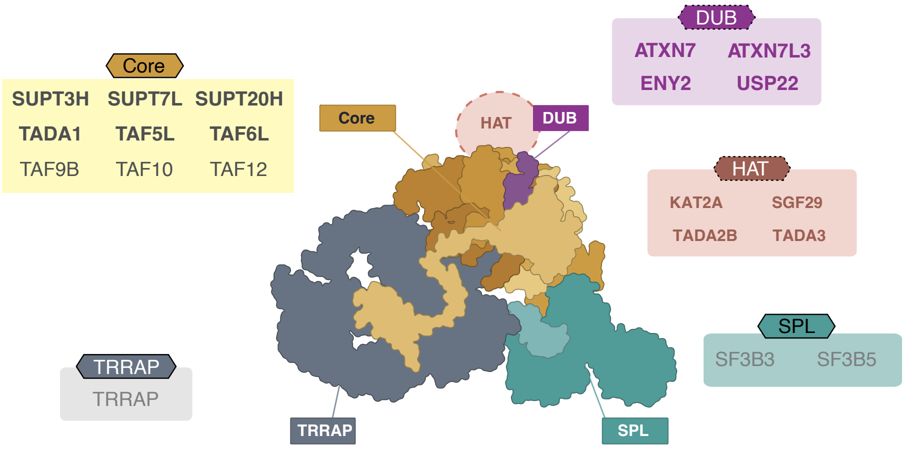

Core
SUPT3H SUPT7L SUPT20H
TADA1 TAF5L TAF6L
TAF9B TAF10 TAF12
DUB
ATXN7 ATXN7L3
ENY2 USP22
HAT
KAT2A SGF29
TADA2B TADA3
SPL
SF3B3 SF3B5
TRRAP
TRRAP
Core
HAT
DUB
TRRAP
SPL


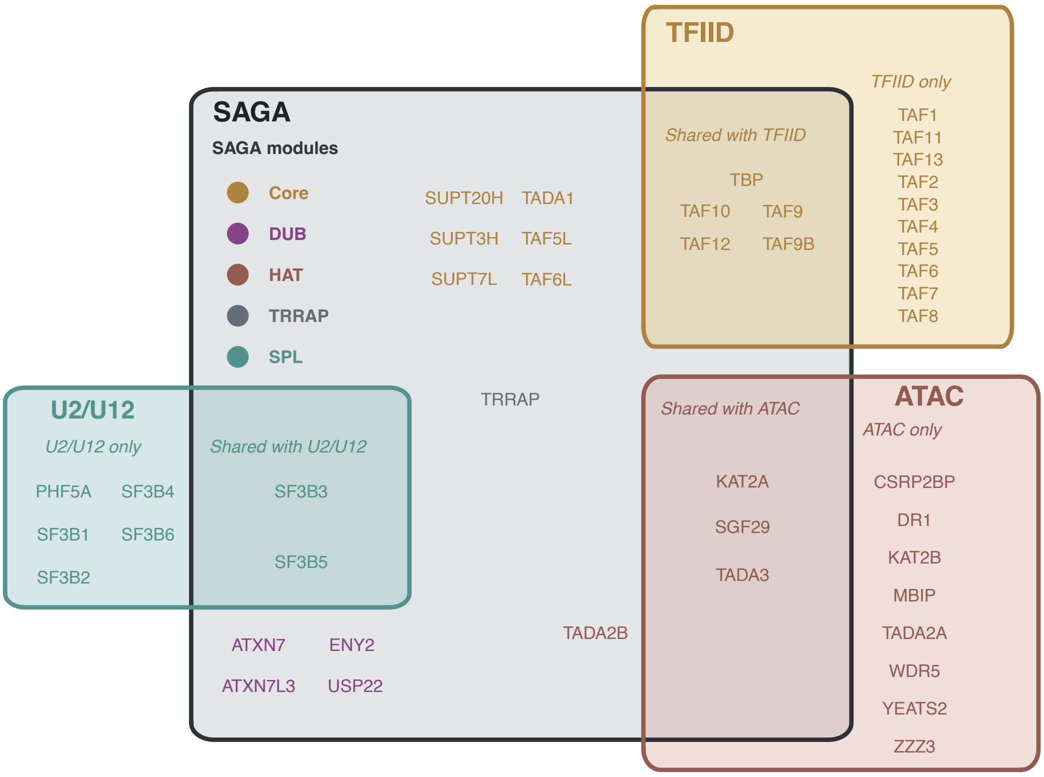

SAGA
SAGA modules
Core
DUB
HAT
TRRAP
SPL
SUPT20H TADA1
SUPT3H TAF5L
SUPT7L TAF6L
TRRAP
TADA2B
ATXN7 ENY2
ATXN7L3 USP22
TFIID
Shared with TFIID
TBP
TAF10 TAF9
TAF12 TAF9B
TFIID only
TAF1
TAF11
TAF13
TAF2
TAF3
TAF4
TAF5
TAF6
TAF7
TAF8
U2/U12
U2/U12 only
PHF5A SF3B4
SF3B1 SF3B6
SF3B2
Shared with U2/U12
SF3B3
SF3B5
ATAC
Shared with ATAC
KAT2A
SGF29
TADA3
ATAC only
CSRP2BP
DR1
KAT2B
MBIP
TADA2A
WDR5
YEATS2
ZZZ3


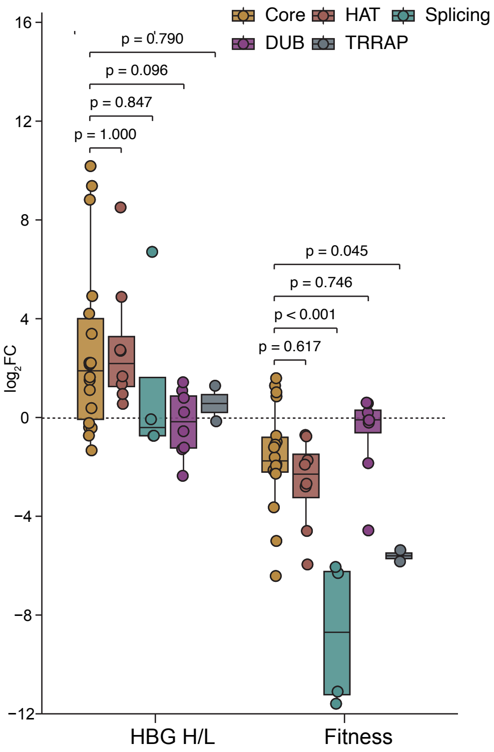

Core HAT Splicing
DUB TRRAP
$log_2$FC
16
12
8
4
0
−4
−8
−12
p = 0.790
p = 0.096
p = 0.847
p = 1.000
p = 0.045
p = 0.746
p < 0.001
p = 0.617
HBG H/L
Fitness

#### Fig.S2

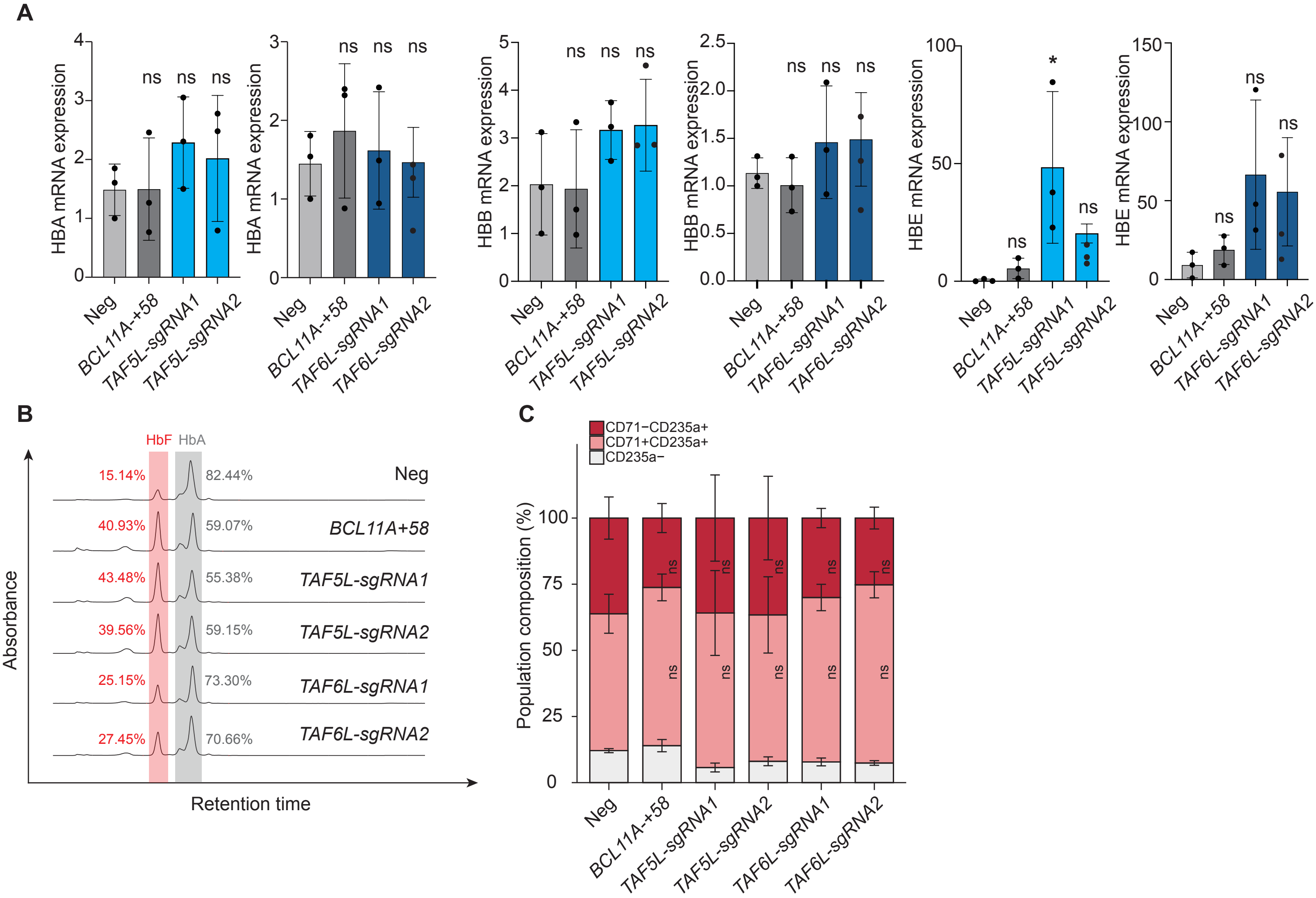

A
HBA mRNA expression
0 1 2 3 4
ns ns ns
Neg
BCL11A-+58
TAF5L-sgRNA1
TAF5L-sgRNA2
HBA mRNA expression
0 1 2 3
ns ns ns
Neg
BCL11A-+58
TAF6L-sgRNA1
TAF6L-sgRNA2
HBB mRNA expression
0 1 2 3 4 5
ns ns ns
Neg
BCL11A-+58
TAF5L-sgRNA1
TAF5L-sgRNA2
HBB mRNA expression
0.0 0.5 1.0 1.5 2.0 2.5
ns ns ns
Neg
BCL11A-+58
TAF6L-sgRNA1
TAF6L-sgRNA2
HBE mRNA expression
0 50 100
ns * ns
Neg
BCL11A-+58
TAF5L-sgRNA1
TAF5L-sgRNA2
HBE mRNA expression
0 50 100 150
ns ns ns
Neg
BCL11A-+58
TAF6L-sgRNA1
TAF6L-sgRNA2
B
Absorbance
Retention time
HbF HbA
15.14% 82.44% Neg
40.93% 59.07% BCL11A+58
43.48% 55.38% TAF5L-sgRNA1
39.56% 59.15% TAF5L-sgRNA2
25.15% 73.30% TAF6L-sgRNA1
27.45% 70.66% TAF6L-sgRNA2
C
CD71−CD235a+
CD71+CD235a+
CD235a−
Population composition (%)
0 25 50 75 100
ns ns ns ns ns
ns ns ns ns ns
Neg
BCL11A-+58
TAF5L-sgRNA1
TAF5L-sgRNA2
TAF6L-sgRNA1
TAF6L-sgRNA2

#### Fig.S3

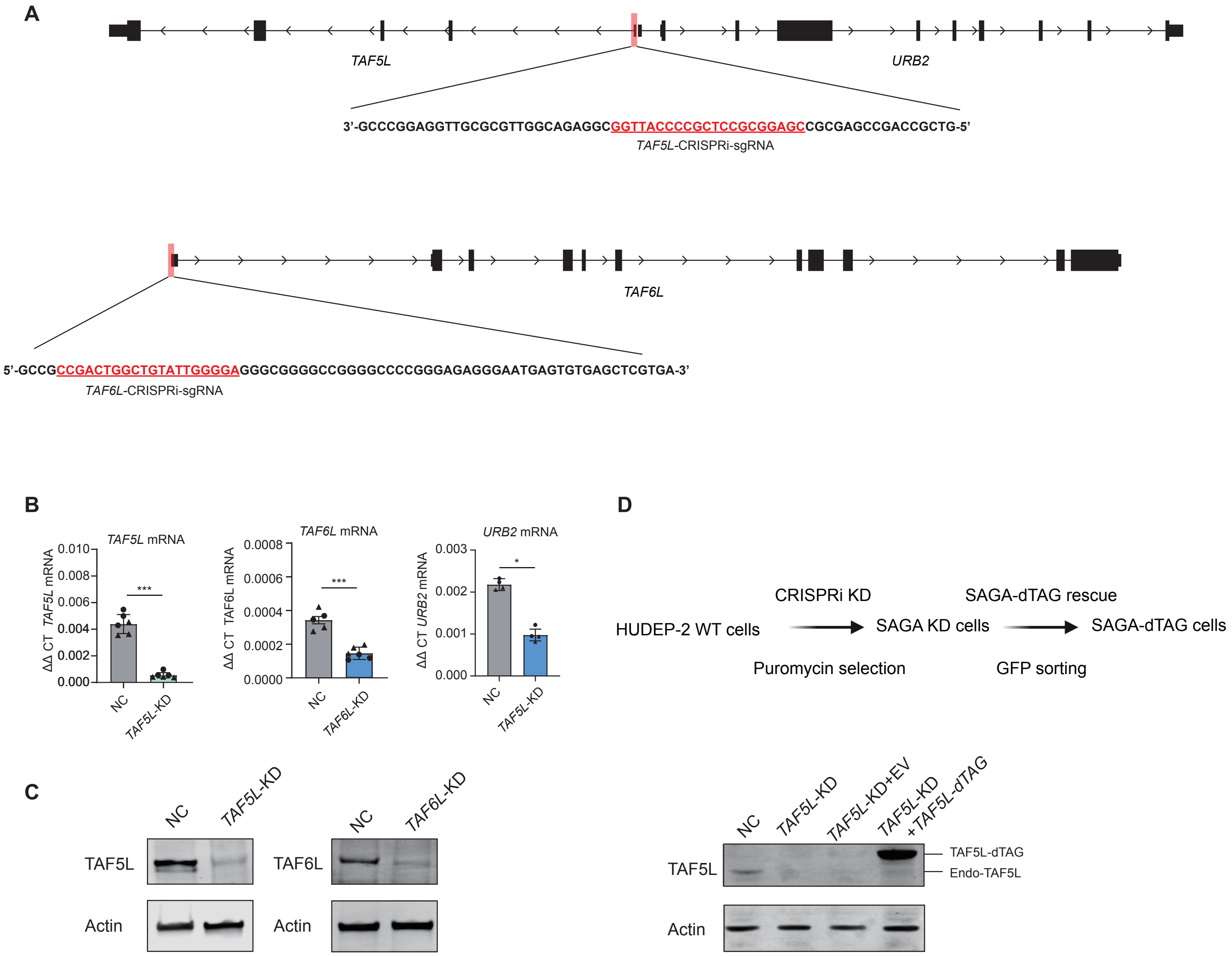

A
TAF5L
URB2
3’-GCCCGGAGGTTGCGCGTTGGCAGAGGCGGTTACCCCGCTCCGCGGAGCCGCGAGCCGACCGCTG-5’
TAF5L-CRISPRi-sgRNA
TAF6L
5’-GCCGCCGACTGGCTGTATTGGGGAGGGCGGGGCCGGGGCCCCGGGAGAGGGAATGAGTGTGAGCTCGTGA-3’
TAF6L-CRISPRi-sgRNA
B
TAF5L mRNA
ΔΔ CT TAF5L mRNA
0.010
0.008
0.006
0.004
0.002
0.000
***
NC
TAF5L-KD
TAF6L mRNA
ΔΔ CT TAF6L mRNA
0.0008
0.0006
0.0004
0.0002
0.0000
***
NC
TAF6L-KD
URB2 mRNA
ΔΔ CT URB2 mRNA
0.003
0.002
0.001
0.000
*
NC
TAF5L-KD
C
NC
TAF5L-KD
TAF5L
Actin
NC
TAF6L-KD
TAF6L
Actin
D
HUDEP-2 WT cells
CRISPRi KD
Puromycin selection
SAGA KD cells
SAGA-dTAG rescue
GFP sorting
SAGA-dTAG cells
NC
TAF5L-KD
TAF5L-KD+EV
TAF5L-KD +TAF5L-dTAG
TAF5L
TAF5L-dTAG
Endo-TAF5L
Actin

#### Fig. S4

**A**

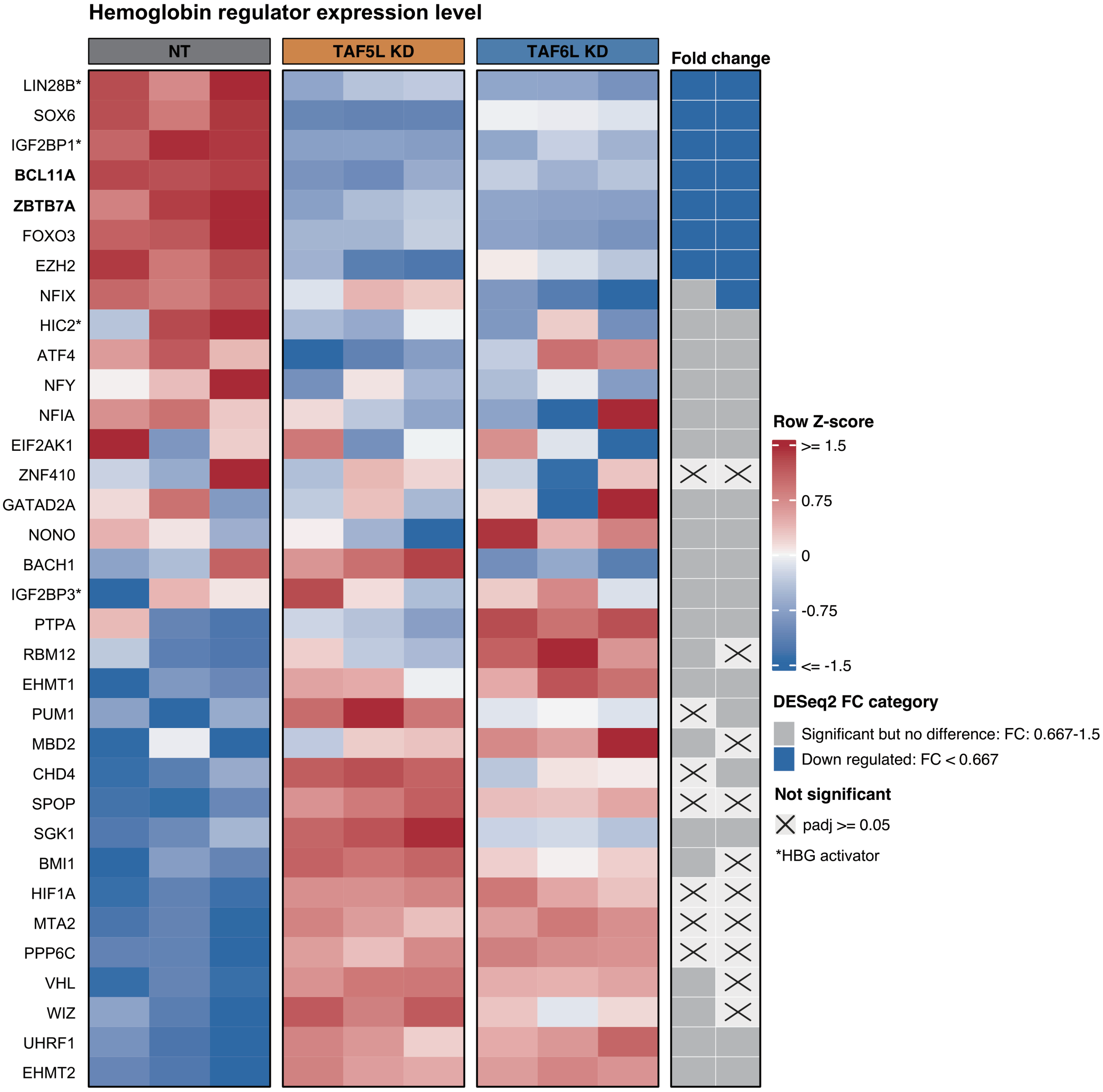

Hemoglobin regulator expression level
NT
TAF5L KD
TAF6L KD
Fold change
LIN28B*
SOX6
IGF2BP1*
BCL11A
ZBTB7A
FOXO3
EZH2
NFIX
HIC2*
ATF4
NFY
NFIA
EIF2AK1
ZNF410
GATAD2A
NONO
BACH1
IGF2BP3*
PTPA
RBM12
EHMT1
PUM1
MBD2
CHD4
SPOP
SGK1
BMI1
HIF1A
MTA2
PPP6C
VHL
WIZ
UHRF1
EHMT2
Row Z-score
>= 1.5
0.75
0
-0.75
<= -1.5
DESeq2 FC category
Significant but no difference: FC: 0.667-1.5
Down regulated: FC < 0.667
Not significant
padj >= 0.05
*HBG activator


**B**

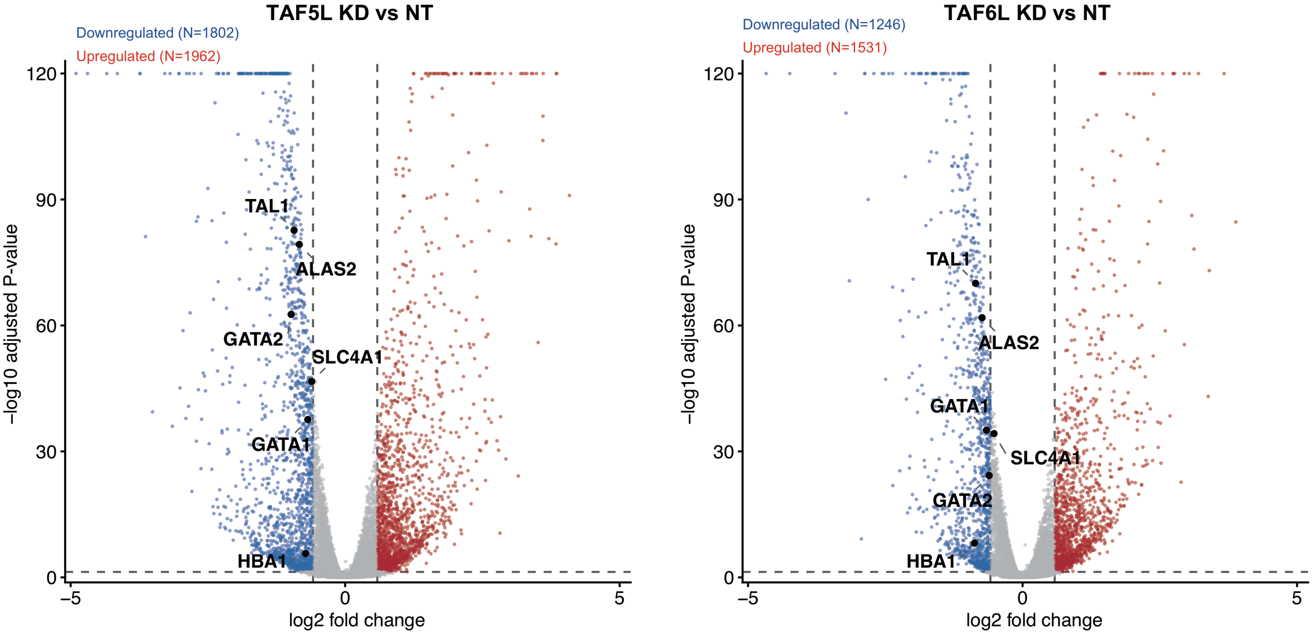

TAF5L KD vs NT
Downregulated (N=1802)
Upregulated (N=1962)
−log10 adjusted P-value
120
90
60
30
0
−5
0
5
log2 fold change
TAL1
ALAS2
GATA2
SLC4A1
GATA1
HBA1
TAF6L KD vs NT
Downregulated (N=1246)
Upregulated (N=1531)
−log10 adjusted P-value
120
90
60
30
0
−5
0
5
log2 fold change
TAL1
ALAS2
GATA1
SLC4A1
GATA2
HBA1

#### Fig. S5

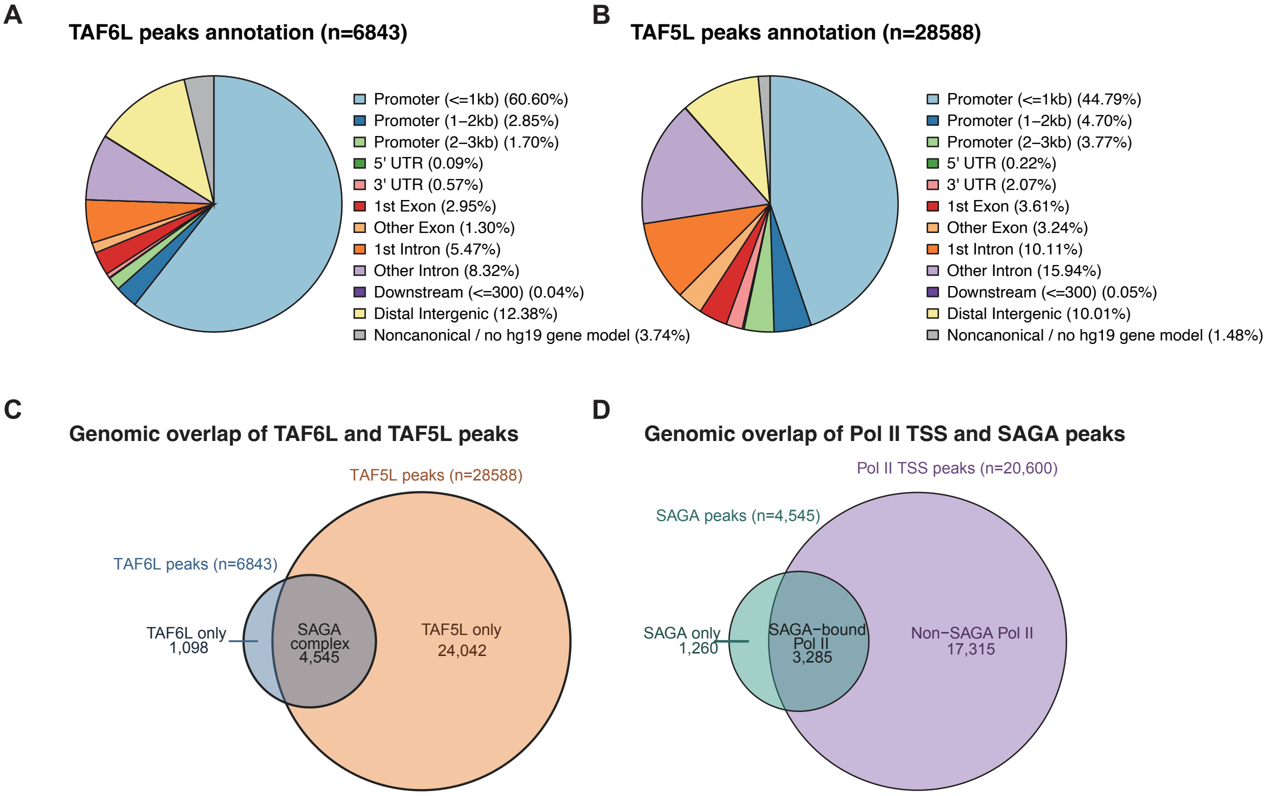

A
TAF6L peaks annotation (n=6843)
Promoter (<=1kb) (60.60%)
Promoter (1−2kb) (2.85%)
Promoter (2−3kb) (1.70%)
5' UTR (0.09%)
3' UTR (0.57%)
1st Exon (2.95%)
Other Exon (1.30%)
1st Intron (5.47%)
Other Intron (8.32%)
Downstream (<=300) (0.04%)
Distal Intergenic (12.38%)
Noncanonical / no hg19 gene model (3.74%)
B
TAF5L peaks annotation (n=28588)
Promoter (<=1kb) (44.79%)
Promoter (1−2kb) (4.70%)
Promoter (2−3kb) (3.77%)
5' UTR (0.22%)
3' UTR (2.07%)
1st Exon (3.61%)
Other Exon (3.24%)
1st Intron (10.11%)
Other Intron (15.94%)
Downstream (<=300) (0.05%)
Distal Intergenic (10.01%)
Noncanonical / no hg19 gene model (1.48%)
C
Genomic overlap of TAF6L and TAF5L peaks
TAF5L peaks (n=28588)
TAF6L peaks (n=6843)
TAF6L only 1,098
SAGA complex 4,545
TAF5L only 24,042
D
Genomic overlap of Pol II TSS and SAGA peaks
Pol II TSS peaks (n=20,600)
SAGA peaks (n=4,545)
SAGA only 1,260
SAGA−bound Pol II 3,285
Non−SAGA Pol II 17,315
